# How Does Data Collection Influence Student Project Ownership in a Course-Based Undergraduate Research Experience?

**DOI:** 10.64898/2026.12.09.772598

**Authors:** Michele Weston, Hudson Beals, Tammy Long

## Abstract

Research experiences provide numerous benefits for undergraduates, including improved research skills, project ownership, and science identity. Although course-based undergraduate research experiences (CUREs) produce many of these benefits, less is known about how specific activities influence outcomes. In this study, we investigated the relationship between collecting data and students’ sense of project ownership. While many CUREs include data collection, it is frequently omitted due to time or resource constraints. Using regression analyses, we found that collecting data increased project ownership and accounted for 4.8% of the variance. Follow-up analyses examined the association between data collection and the two dimensions of project ownership: content ownership, which reflects sense of responsibility, personal investment, and overcoming challenges, and emotional ownership, which reflects positive emotions toward the project (e.g., happiness, surprise). We found that the association was primarily driven by emotional ownership, whereas differences in content ownership were comparatively smaller. These findings provide insight into how data collection may shape students’ experiences in CUREs by supporting project ownership. Our study also demonstrates that investigating CURE outcomes at the level of individual activities provides a productive way of exploring the processes that underlie specific student outcomes.

## Introduction

Mentored research experiences are fundamental for training future scientists, but their limited availability makes them inaccessible to most students, excluding many from the benefits these experiences can provide (Linn et al., 2015). Selection criteria (e.g., test scores, grades, prior experiences) may also advantage students from well-resourced schools or families that can provide additional career preparation and training opportunities (Linn et al., 2015). Research experience provides undergraduates with cognitive, psychosocial, and behavioral benefits such as opportunities to apply content knowledge and technical skills (Hanauer et al., 2012; Jordan et al., 2014; Rowland et al., 2012; Shaffer et al., 2010), improved communication and collaboration skills (Jordan et al., 2014; Shaffer et al., 2010), and increased motivation and self-efficacy (Jordan et al., 2014; Kloser et al., 2013; Milner-Bolotin, 2001). Evidence shows that some of these short and medium-term benefits lay the foundation for longer-term outcomes—such as stronger science identity, clarified career goals, and greater persistence in science—that promote diverse representation in scientific fields (Graham et al., 2013; Hanauer et al., 2012, 2016; Indorf et al., 2019; Jordan et al., 2014).

While mentored research is an ideal training model, it is out of reach for most students (Linn et al., 2015). One way of scaling up access to undergraduate research experiences is through course-based undergraduate research experiences (CUREs). CUREs embed inquiry-based research projects into science courses, and emphasize opportunities for project iteration, collaboration, and making discoveries relevant to the scientific community (Auchincloss et al., 2014; Corwin, Runyon, et al., 2015). The design of CUREs varies greatly as they offer flexibility in the activities and scientific practices that are included (Corwin, Graham, et al., 2015). There are several factors that affect these instructional design decisions, such as the learning goals of the project and constraints on time, space, and resources. While evidence shows that CUREs promote several desirable student outcomes (Hanauer et al., 2012), we have limited understanding of how specific CURE design features and activities influence these outcomes. By better connecting specific CURE elements to outcomes, we can better design them to be more efficient, effective, and equitable.

### Modeling the Study of CUREs

A systems approach to evaluation (Brown Urban & Trochim, 2009; Urban et al., 2014) is one way of investigating the directional relationships between CURE activities and outcomes (Corwin, Graham, et al., 2015). As used by Corwin et al. (2015), this approach involves the theoretical modeling of relationships within CUREs and the development of hypothesized relationships. In turn, these path models can direct CURE research into the causal mechanisms behind desirable student outcomes. Since CUREs typically involve several activities, ‘mini-models’ narrow the focus of the model to a subset of activities and outcomes most relevant to the research aims of the study. At the same time, the relationships provide theoretical context for those aims (Corwin, Graham, et al., 2015). Accordingly, Figure 1 is a conceptual mini-model adapted from Corwin et al. (2015) focusing on project ownership. It incorporates updated theory and highlights the proposed relationship examined by the present study.

**Figure 1.**
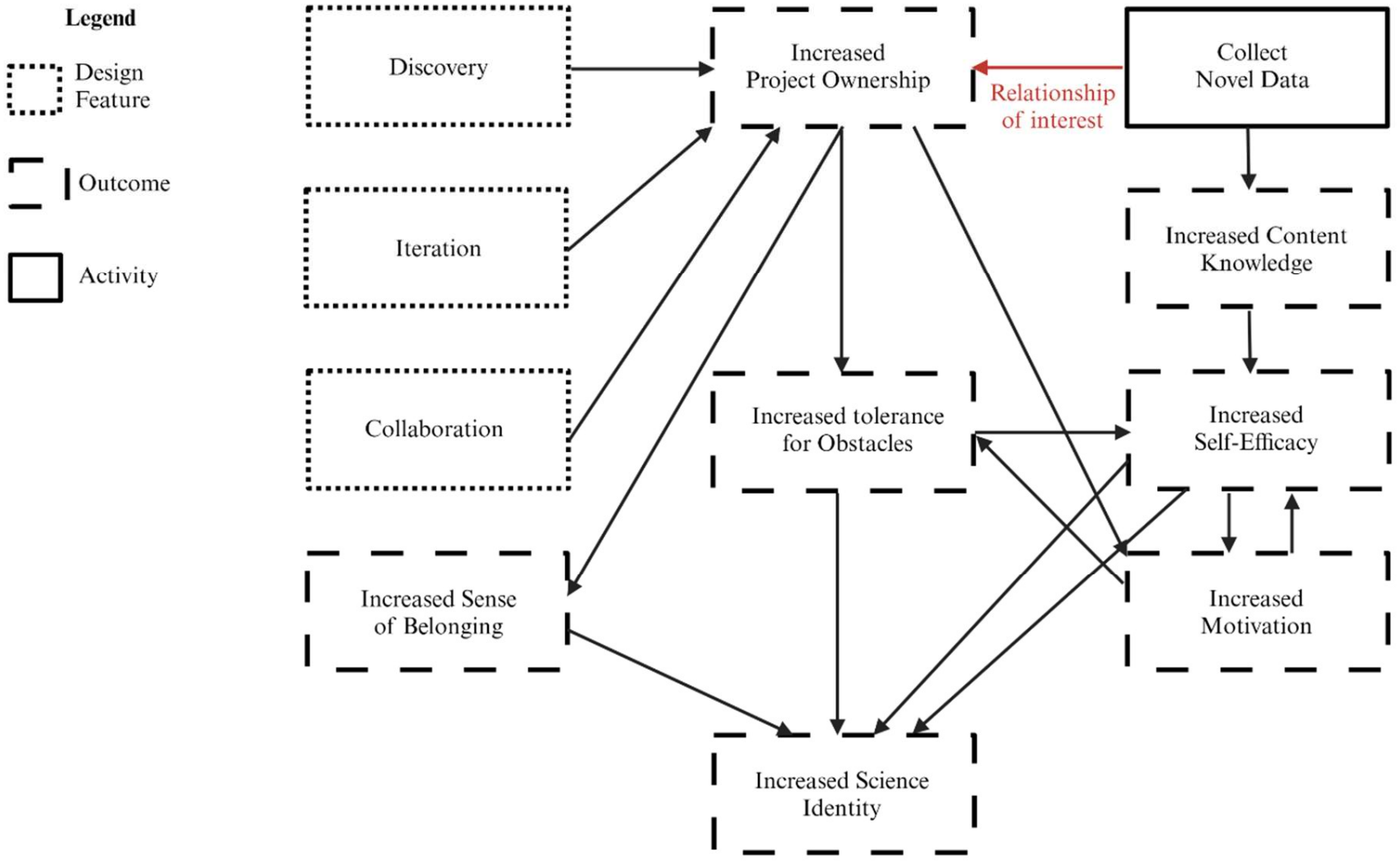
Project ownership mini-model showing the activity-outcome pair of interest in the present study within the context of related outcomes. This figure is adapted from ‘*Ownership Mini Model*’ in Corwin et al. (2015) p. 6 and additionally incorporates findings from Corwin et al. (2018) and Cooper et al. (2019).

### Data Collection and CURE Outcomes

One common CURE activity is collecting data, which can sometimes be limited due to practical constraints. In those situations, instructors often rely on externally provided data (e.g., Hewitt et al., 2023). However, little is known about how this design choice influences student outcomes in a CURE. In one study of a CURE that incorporated externally provided data (Hewitt et al., 2023), the authors found that students achieved outcomes comparable to those reported in CUREs in which students collected their own data, including similar gains in content knowledge, research self-efficacy, science identity, and sense of belonging. However, because these comparisons were made across different CUREs in different contexts, the specific factors driving these outcomes remain unclear. In contrast, Cooper et al. (2020) set up an experiment within a CURE, where all participants collected data and were randomly assigned to analyze either their own data or externally provided data. Students who analyzed their own data reported higher science identity and emotional ownership, a dimension reflecting positive emotions toward the project (Hanauer & Dolan, 2014), than those who analyzed externally provided data. In contrast, the groups did not differ in content ownership (Hanauer & Dolan, 2014), which reflects students’ sense of responsibility, personal investment, and overcoming challenges. While Cooper et al.’s study did not directly test the effect of novel data collection, it highlights the potential influence of data origination on student outcomes. Further research is needed to understand what drives these effects.

### Project Ownership

One way to examine how students experience CUREs is through project ownership, a psychosocial construct that describes how a person positions themself with respect to their research experience (Hanauer et al., 2022). Investigators often define project ownership by referencing Wiley’s (2009) review of the concept of ownership of learning in education research. Wiley identified three conceptualizations of ownership of learning: 1) ownership as right and responsibility, where the student has freedom and self-determination in their learning, along with responsibility for the learning and its outcomes, 2) ownership as buy-in, which refers to the student’s commitment to or investment in their learning, and 3) ownership as identifying with, which emphasizes the strength of the student’s relationship with their learning, such as a feeling of personal connection to the work or topic. Researchers in biology education have examined project ownership in undergraduate research experiences and CUREs, identifying factors that overlap with Wiley’s definitions. Hanauer et al.’s work aligns with Wiley’s conceptualization of right and personal connection while emphasizing additional elements such as the role of mentorship, expressions of excitement and interest, overcoming challenges, and positive emotional responses to the project (Hanauer et al., 2012; Hanauer & Dolan, 2014). Together, these perspectives highlight the multifaceted cognitive, social, and affective nature of project ownership.

Project ownership’s measurement reflects this comprehensive view, with researchers identifying the two dimensions of content ownership and emotional ownership (Hanauer & Dolan, 2014). Operationalizing project ownership has led to investigations of CURE design features that contribute to developing a sense of ownership. For example, Corwin et al. (2018) explored the relationship between the CURE design features of opportunities for discovery, iteration, and collaboration and students’ project ownership, finding that all three design features were positively related to content ownership while collaboration and iteration were related to emotional ownership. In a similar comparison, Cooper et al. (2019) found that opportunities for discovery and collaboration were related to both dimensions of project ownership. Investigating these broad design features contributes to understanding which general aspects of CUREs are associated with project ownership. However, examining individual CURE activities would provide finer-grained insight into how specific elements of the CURE relate to students’ sense of ownership, and could inform the design of CUREs that promote this outcome.

### Research Problem

Many relationships between CURE activities and outcomes are poorly understood, and we need a better understanding of how to best support students in attaining desired benefits. Given the substantial time and resources required to implement CUREs, understanding how specific activities contribute to outcomes can also help educators make informed decisions about course design. In this study, we ask: how does engaging in novel data collection influence students’ project ownership in a biology CURE? We predict that engaging in data collection will positively influence project ownership due to an increase in students’ personal connection to the data and investment of effort in the project.

## Methods

In this study, we used a quasi-controlled experimental design and quantitatively examined the relationship between participation in data collection and undergraduate biology students’ sense of project ownership in a CURE.

### Study context

We collected data across the Fall 2024 and Spring 2025 semesters of an introductory organismal and population biology lecture course at a large research university. General course topics included genetics, evolution, and ecology. Designed for life science majors, the course typically enrolls second-year students following students’ completion of introductory prerequisite courses in general chemistry and cellular and molecular biology. Students in this course participate in a CURE in which they explore long-term ecological data about autumn phenology (specifically, leaf fall and color change) in a subset of campus trees. Systematic data collection for this CURE began in 2017 and has resulted in a long-term database containing detailed records of leaf fall and color change for over 200 campus trees. Each year, students contribute over 120,000 unique observational records that continue to grow the database. Because of the study system at the center of the CURE (autumn tree phenology), semesters differ in ways that create natural variation in students’ opportunities to engage in data collection. In fall semesters, each student collects weekly phenology data for two trees. In spring semesters, students cannot collect new tree data because leaf senescence has already ended. However, students in both semesters may use the database to help develop hypotheses and practice analyzing and interpreting data. The natural variation between semesters due to seasonal differences therefore creates a unique opportunity to examine how participation in novel data collection influences project ownership.

For this study, we selected one section in each of two semesters (fall and spring) taught by the same instructor. The instructional materials and approaches were highly similar across semesters, with only minor adjustments to course activities. Student teams were created at the beginning of the semester using the CATME Team-Maker survey (*CATME Project*, n.d.). These teams worked together during in-class activities and on three group projects that largely took place outside of class.

During the fall semester, background content was provided on phenology and its importance to understanding ecosystems in the first week of the course. These students were then instructed on proper estimation for both percentage of leaf color change and percentage of leaf fall, and each student was assigned two campus trees for which to take these weekly observations. During the remaining weeks of the course, the instructor conducted biweekly check-ins during class to facilitate discussions about the measurement accuracy of students’ observations and potential hypotheses about factors affecting leaf fall and color change. In total, the instructional time devoted to tree observations was approximately 75 minutes. Students’ participation in observational data collection accounted for 5% of the final course grade. Students also completed final projects to present the results of their phenology investigation, and the project accounted for 4.3% of the course grade. In contrast, students in spring semester were provided phenology content when they began their research projects. Student teams compiled datasets using the longitudinal phenology database and presented the results of their investigations as a final project. The project accounted for 4.3% of students’ final course grade. In sum, the research project including observations and the final presentation accounted for 9.3% of students’ course grade in the fall semester, whereas the research project in the spring semester was worth 4.3% of the course grade.

### Participants

Overall, 113 out of 159 students enrolled in fall semester consented to participate in the study (data collectors) and 105 out of 163 students enrolled in the spring semester consented to participate (non-data collectors). Out of those who consented to participate, 95 students from the fall semester completed the Project Ownership Survey (see below), and 87 students completed it in the spring semester. Demographic data are presented in Table 1 excluding 6 participants from the fall and 11 participants from the spring who chose not to disclose demographic information.

**Table 1.** Participant Demographics by Semester.

|  | Fall<br>(n=89) | Spring;<br>(n=76) |
|---|---|---|
| Data Collection | Yes | No |
| Sex |  |  |
| Male | 25 | 13 |
| Female | 64 | 63 |
| Race/Ethnicity |  |  |
| Asian | 4 | 9 |
| Black/African American | 3 | 4 |
| Hispanic/Latino | 8 | 8 |
| White | 69 | 51 |
| Two or More Races | 5 | 2 |
| Not Specified | 0 | 2 |
| Rank |  |  |
| First-year | 0 | 0 |
| Second-year | 49 | 40 |
| Third-year | 25 | 23 |
| Fourth-year | 11 | 13 |
| Mean GPA | 3.55 | 3.57 |
| SD GPA | .42 | .46 |

### Project Ownership Survey

To measure project ownership, students were offered to take the Project Ownership Survey (POS; Hanauer & Dolan, 2014) at the end of the CURE for a small amount of extra credit. The POS is a 16-item measurement instrument that has been used extensively to investigate project ownership within CUREs (e.g., Cooper et al., 2020; Hewitt et al., 2023; Satusky et al., 2022). Each item in the POS measures participants’ level of agreement on a five-point scale ranging from strongly disagree (1) to strongly agree (5). Project ownership’s measurement reflects a multidimensional view, with researchers identifying two dimensions: content ownership and emotional ownership (Hanauer et al., 2016; Hanauer & Dolan, 2014). These two dimensions comprise two subscales that make up the POS. The complete POS is presented in Table 2.

**Table 2.**
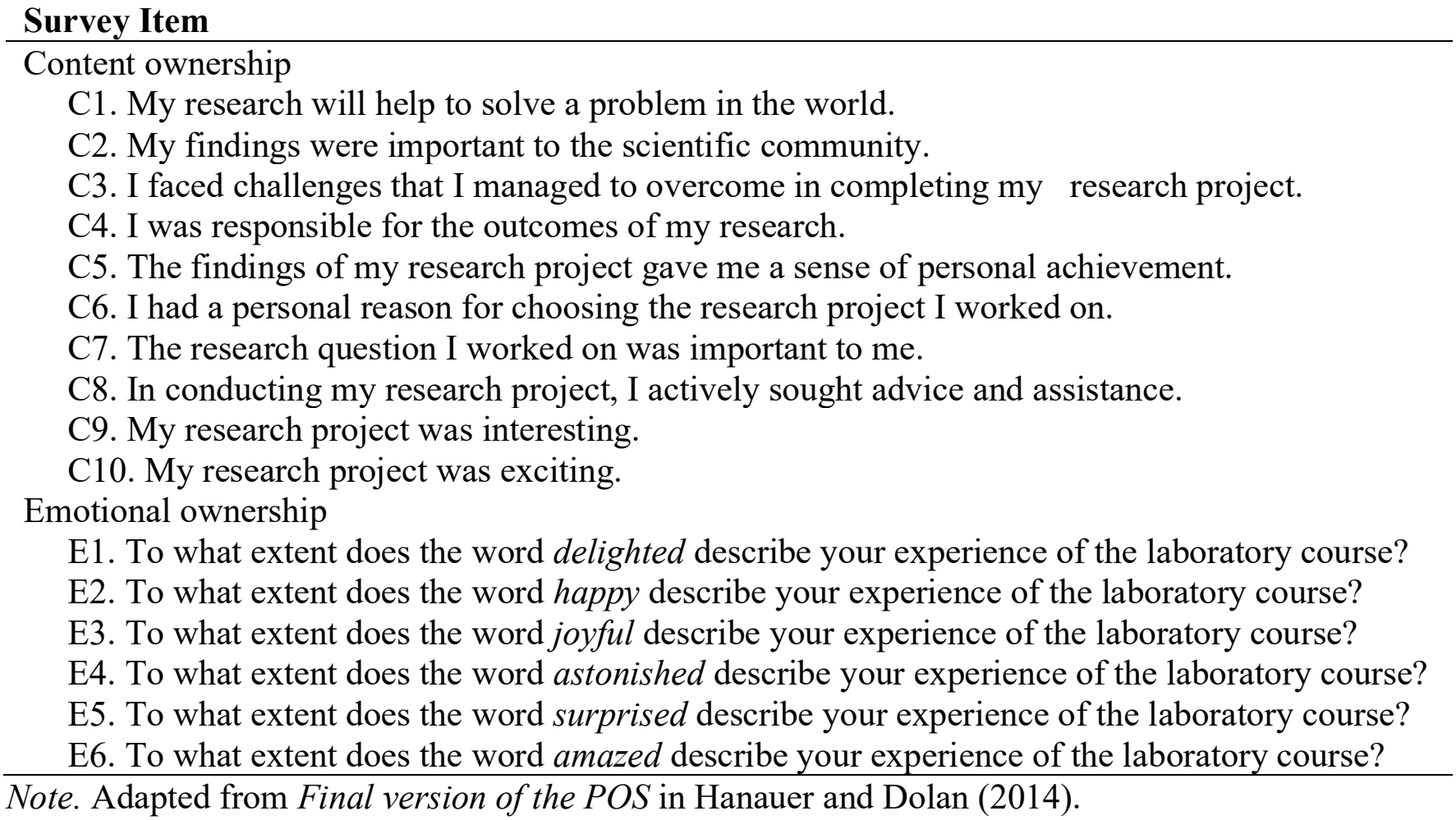
Project Ownership Survey Items.

### Variables

The independent variable of data collection was treated as a nominal variable with two categories: data collectors and non-data collectors. Overall project ownership was treated as a continuous variable and calculated by summing participants’ responses across all survey items, resulting in a range of 1 to 75. Similarly, content ownership and emotional ownership were treated as continuous variables and calculated by summing participants’ responses to the items within each subscale, with possible scores ranging from 1 to 45 and 1 to 30, respectively. We included student group as a random effect and GPA as a fixed effect in the analysis. Student group is commonly treated as a random effect in education research (Theobald, 2018) and GPA is a variable that is sometimes associated with student outcomes (Erdriani et al., 2026; Kuh et al., 2007). GPA was measured at the start of the course and treated as a continuous variable on a 4-point scale. Student group referred to the teams of three to four students who worked together on a research project.

### Data Analysis

We first conducted a confirmatory factor analysis on the results of the POS, followed by regression analyses to investigate the relationship between data collection and project ownership. The confirmatory factor analysis examines the structural relationships between survey items and can provide evidence of how its performance in this context compares to its use in other contexts. We conducted all analyses using the R software for statistical computing (R Core Team, 2024), using the ‘lavaan’ (Rosseel, 2012), ‘psych’ (Revelle, 2026), ‘bbmle’ (Bolker & R Development Core Team, 2023), and ‘car’ (Fox & Weisberg, 2019) packages.

Regression analyses have previously been used to examine relationships between attributes of a CURE and student outcomes (e.g., Casper & Laporte, 2024; Corwin et al., 2018, 2022; Rodenbusch et al., 2016). In this study we conducted a preliminary model comparison to evaluate whether a data collection × GPA interaction or a random effect for student group improved model fit. In this comparison, we used a series of nested regression models, including both ordinary least squares and mixed-effects models. Models included (a) Project ownership ∼ Data Source + GPA, (b) Project ownership ∼ Data Source + GPA + Data Source×GPA, and (c) Project ownership ∼ Data Source + GPA + Data Source×GPA + (1|Group). Models were compared using Akaike’s Information Criterion corrected for small sample size (AICc). Because model comparisons involved differing fixed-effect structures, mixed-effects models were estimated using maximum likelihood (REML = FALSE). The model with the lowest AICc and strongest support was retained for interpretation.

We then tested our hypothesis by determining the unique contribution of data collection to the variance in project ownership beyond GPA. To do this, we compared a model containing GPA alone with a model containing both GPA and data collection. The increase in explained variance (ΔR^2^) was used to estimate the proportion of variance in project ownership attributable to data collection beyond cumulative GPA.

We conducted a follow-up analysis to determine whether the association between data collection and project ownership was driven primarily by content ownership or emotional ownership. To do so, we repeated the model comparison analyses separately for each subscale.

## Results

Descriptive statistics for study variables are presented in Table 3. Project ownership was slightly higher for data collectors (M=51.3, SD=10.5) than non-data collectors (M=46.5, SD=9.4), including for both ownership subscales. Mean GPA was comparable across data collectors (M=3.55, SD=.42) and non-data collectors (M=3.57, SD=.46).

**Table 3.**
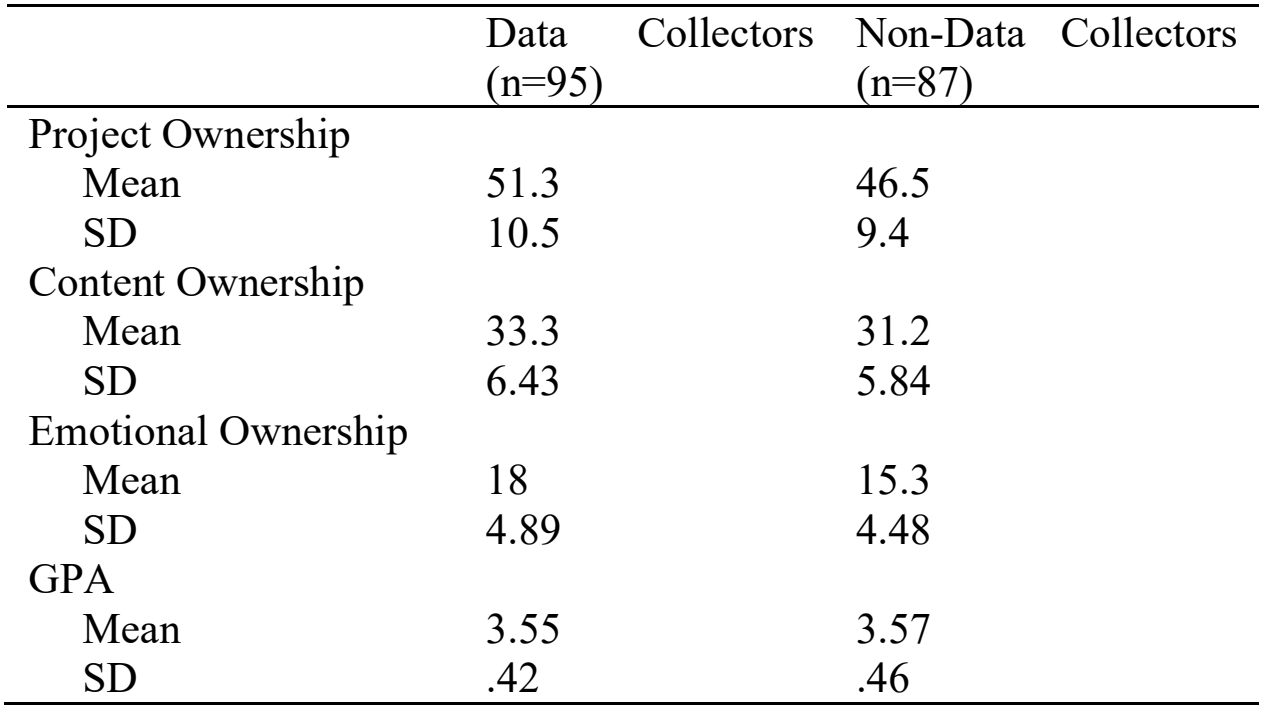
Descriptive Statistics by Data Collection.

### Confirmatory Factor Analysis

We conducted this confirmatory factor analysis (CFA) following the approach described by Knekta et al. (2019). The CFA is used to confirm the theoretical relationship between items on the measurement instrument. We first screened the data to evaluate CFA assumptions and determine its suitability for factor analysis. We then specified and evaluated the measurement model using CFA.

#### Properties of the Data

All participants completed the full POS; therefore, there were no missing survey data. Seventeen students did not disclose demographic information and were therefore removed from the dataset because they were missing GPA data, which was included as a fixed effect in our models. We did not check for outliers in student rank (first-year, second-year, etc.), GPA, or responses to individual survey items as these variables are each bounded within a narrow range.

We screened the data for factorability, or the extent to which there are sizable correlations between items, using the Kaiser-Meyer-Oklin Measure of Sampling Accuracy (KMO; Cohen et al., 2018). The measurement sampling accuracy value was above 0.8 overall (MSA=.88) and for all individual items, indicating good factorability. We also assessed factorability by visually examining an inter-item-correlation matrix. A large proportion of the inter-item correlations exceeded 0.3, meaning the corresponding items are expected to load onto the same factor (Cohen et al., 2018).

We assessed univariate normality by examining item-level skewness and kurtosis. Using a cutoff of |2.0| for both indices (Bandalos & Finney, 2018), we found that all items fell within acceptable limits, supporting the assumption of univariate normality. We tested for multivariate normality using Mardia’s Test (Mardia, 1974) with 3.0 as a cutoff for both skewness and kurtosis (Bandalos & Finney, 2018). Mardia’s test indicated significant multivariate skewness, χ^2^(816) = 1238.09, p < .001, and significant multivariate kurtosis (z = 4.12, p < .001), indicating non-normality at a level outside of our guideline. As a result, we chose an estimation method suited for non-normally distributed data (Bandalos & Finney, 2018). Linearity was assessed by visually inspecting scatter plots of inter-item relationships. The plots suggested approximately linear associations among the items, supporting the use of factor analysis.

#### Measurement Model Specification

We specified the CFA model using the robust maximum likelihood (MLR) estimator which accounts for non-normality (Tabachnick & Fidell, 2013). To align with the factor structure proposed by Hanauer and Dolan (2014), we specified a two-factor CFA, with items C1–C10 loaded onto the content ownership subscale and items E1-E6 loaded onto the emotional ownership subscale. Correlation between the two factors was allowed. For model identification, one factor loading on each latent factor was fixed to 1.0, thereby setting the scale of the latent variables.

#### Measurement Model Evaluation

Results from the two-factor CFA indicated that, in our population, the data did not support the model specified. SRMR was 0.08, CFI was 0.805, and RMSEA was 0.08, suggesting poor fit. To explore the model misfit, we examined correlation residuals and modification indices. Two sets of item pairs, C1 with C2 (r=.29; MI=46.76) and C6 with C7 (r=.29; MI=47.32), showed substantial correlation error in both the correlation residuals and modification indices, which indicates that those pairs correlate above and beyond the shared variance by the other items on the factor. Item pairs showing high correlation error in one measure of fit but not the other were C2 with E6 (r=.29) and E4 with E6 (MI=51.1). Additional sources of misfit are shown in the Supplemental Materials. Because our goal was to evaluate the fit of the theorized measurement model rather than identify an alternative factor structure, we did not make post hoc modifications or pursue additional dimensionality analyses after identifying sources of local misfit.

### Regression Analysis

We conducted model comparisons to examine whether participation in data collection predicted project ownership after accounting for GPA. The model comparisons best supported the additive model (Project Ownership = Data Collection + GPA), as shown in Table 4 (AICc = 1206.7, weight = .68). Models including a data collection × GPA interaction (ΔAICc = 2.1) or a random intercept for group (i.e. student team; ΔAICc = 4.3) received less support. Consistent with this result, the estimated variance associated with the random effect of group was approximately zero, meaning there was negligible variation in project ownership across groups.

**Table 4.** Model Comparison.

| Predictors | AICc | ΔAICc | Weight |
|---|---|---|---|
| Data Collection + GPA + Data Collection × GPA + (1\|Group) | 1211.0 | 4.36 | 0.08 |
| Data Collection + GPA + Data Collection × GPA | 1208.9 | 2.15 | 0.24 |
| Data Collection + GPA | 1206.7 | 0.04 | 0.68 |

To determine whether data collection explained variation in project ownership beyond GPA, we compared a model containing GPA alone with the selected additive model. Adding data collection significantly improved model fit, F(1, 158) = 8.04, p = .005. Inclusion of data collection increased the explained variance from R^2^ = .005 to R^2^ = .053, corresponding to an increase of ΔR^2^ = .048. This ΔR^2^ indicates that data collection accounted for approximately 4.8% additional variance in project ownership beyond GPA. After choosing the model we used variance inflation factors to check for multicollinearity among the predictor variables. Variance inflation factors were below typical thresholds for Data Collection (VIF=1.00) and GPA (VIF=1.00) (James et al., 2023), indicating acceptable multicollinearity.

Parameter estimates for the final model are shown in Table 5. Controlling for GPA, students who collected data reported project ownership scores that were, on average, 4.52 points higher than students who did not collect data (b = 4.52, SE = 1.60, p = .005). Figure 2 displays the final model’s predicted overall project ownership scores by data collection.

**Table 5.**
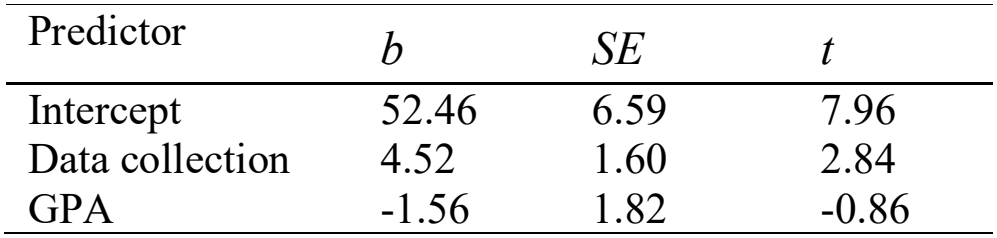
Final model.

| Predictor | *b* | *SE* | *t* |
|---|---|---|---|
| Intercept | 52.46 | 6.59 | 7.96 |
| Data collection | 4.52 | 1.60 | 2.84 |
| GPA | -1.56 | 1.82 | -0.86 |

**Figure 2.**
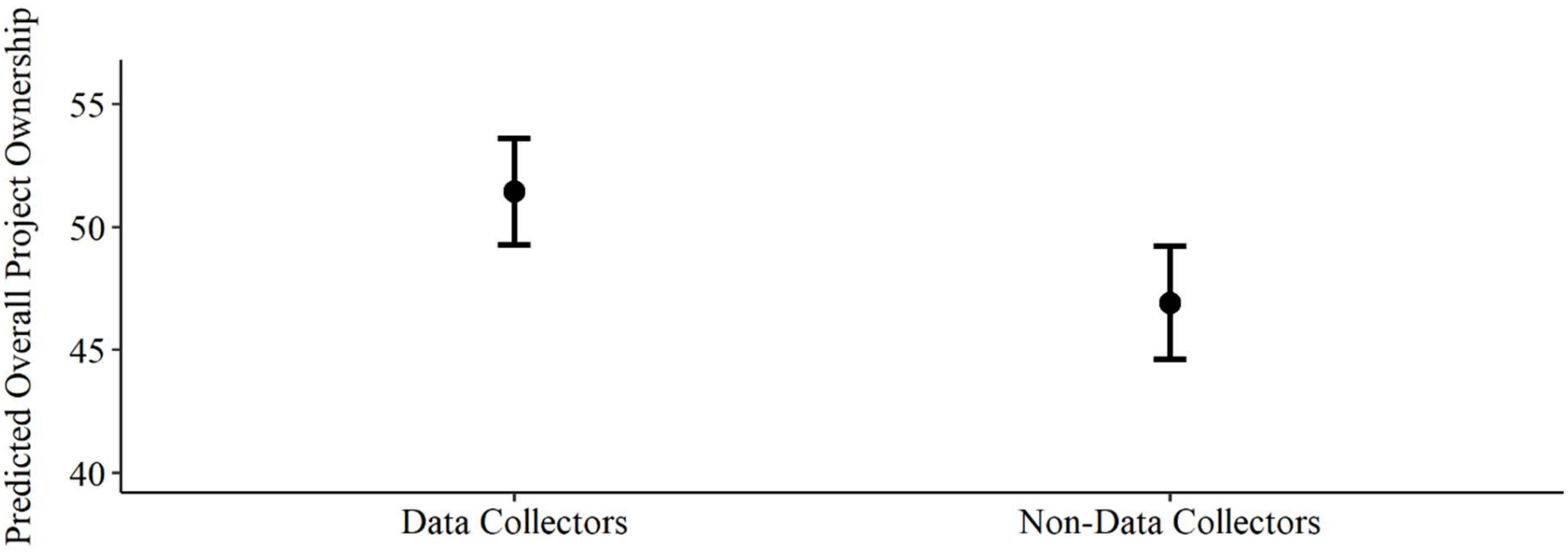
Predicted project ownership by data collection. Points represent model-predicted values and error bars represent 95% confidence intervals. Sample sizes were n = 95 for data collectors and n = 87 for non-data collectors.

### Project Ownership: Content and Emotion Subscales

To determine whether the relationship between data collection and project ownership was driven primarily by content ownership or emotional ownership, we repeated the model comparison analyses separately for each subscale.

#### Content Subscale

To keep our analysis of content ownership parallel to our analysis of overall project ownership, we compared a model containing cumulative GPA alone with the selected additive model. Adding data collection did not significantly improve model fit, F(1, 158) = 3.68, p = .057. Inclusion of data collection increased the explained variance from R^2^ = .003 to R^2^ = .026, corresponding to an increase of ΔR^2^ = .023. Thus, data collection accounted for approximately 2.3% additional variance in content ownership beyond cumulative GPA. Parameter estimates for the final content ownership model are shown in Table 5. Controlling for cumulative GPA, students who collected data reported content ownership scores that were, on average, 1.88 points higher than students who did not collect data (b = 1.88, SE = 0.98, p = .057).

#### Emotion subscale

For emotional ownership, adding data collection significantly improved model fit, F(1, 158) = 12.11, p = < .001. Inclusion of data collection increased the explained variance from R^2^ = .006 to R^2^ = .078, corresponding to an increase of ΔR^2^ = .071. Thus, data collection accounted for approximately 7.1% additional variance in emotional ownership beyond cumulative GPA. Parameter estimates for the final emotional ownership model are shown in Table 6. Controlling for cumulative GPA, students who collected their own data reported emotional ownership scores that were, on average, 2.64 points higher than those of students who did not collect data (b = 2.64, SE = 0.76, p < .001).

**Table 6.** Models of overall project ownership and its subscales.

| Outcome | b (Data Collection) | SE | p | ΔR<sup>2</sup> |
|---|---|---|---|---|
| Overall Project Ownership | 4.52 | 1.60 | 0.005 | .048 |
| Content Ownership | 1.88 | 0.98 | .057 | .023 |
| Emotional Ownership | 2.64 | 0.76 | .0006 | .071 |

## Discussion

Although CUREs incorporate many distinct activities, studies have often examined CURE outcomes at the level of the overall research experience rather than investigating how specific activities contribute to those outcomes (e.g., Corwin et al., 2018; Corwin, Runyon, et al., 2015; Jordan et al., 2014). While that approach provides insight into the potential of CUREs to foster desired outcomes, it remains unclear how those outcomes develop. To address this gap, we examined one specific activity common to many CUREs, student data collection, and its relationship with project ownership. Our findings suggest that examining CURE outcomes at the level of individual activities may be a productive way of developing and testing hypotheses about the mechanisms that underlie specific student outcomes.

This study contributes to the CURE literature by providing evidence that data collection may play a role in students’ development of project ownership. Consistent with our hypothesis, data collection contributed to project ownership across semesters (4.8% of variance). Follow-up analyses suggested that this relationship was primarily associated with students’ positive emotional responses to their work. Prior research has shown that project ownership is likely influenced by multiple aspects of the research experience, such as opportunities for discovery, iteration, and collaboration . Our findings expand on this theory by providing evidence that data collection may be a more fine-grained factor contributing to project ownership. Figure 3 presents an updated conceptual model illustrating the relationship between data collection and project ownership in the present context.

**Figure 3.**
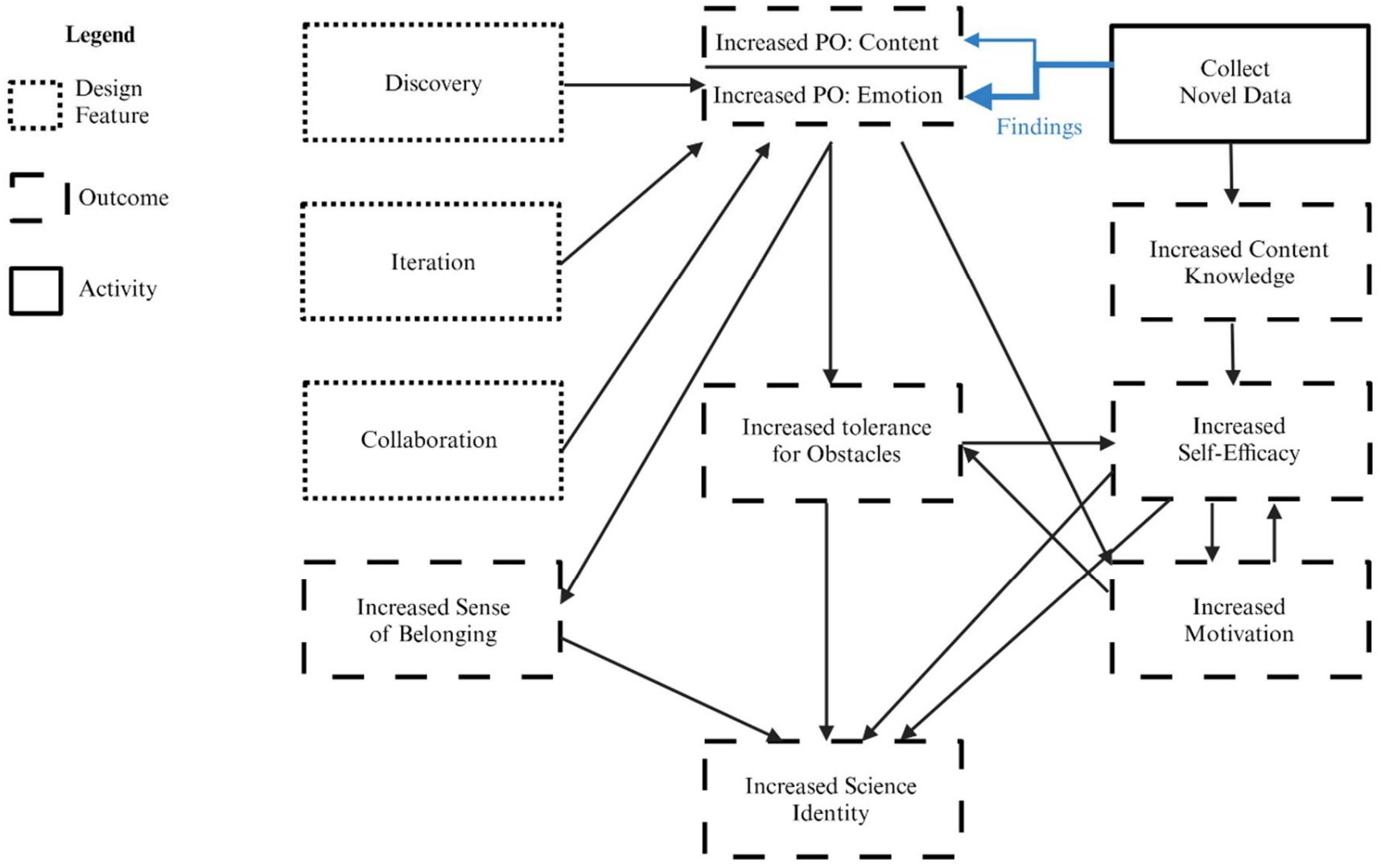
Updated project ownership mini-model that incorporates the findings from the present study. This figure is adapted from ‘*Ownership Mini Model*’ in Corwin et al. (2015) p. 6 and additionally incorporates findings from Corwin et al. (2018) and Cooper et al. (2019).

One possible explanation for the connection between data collection and project ownership is that collecting data positioned students as active participants who directly observed the phenomenon of interest, thus fostering a stronger sense that the project belonged to them. Our results further suggested that positive emotional experiences were strongly represented in the association between data collection and students’ sense of ownership. It is possible that students’ positive emotional responses to the project were influenced by their experiences observing the changing color of campus trees, which may be specific to this CURE. Studies have shown that spending time in nature can improve health and well-being (Baklien et al., 2024; Olivos & Clayton, 2017; Souter-Brown, 2025), both of which incorporate emotional health (Alcamo et al., 2003). This relationship has also been observed on a college campus. Souter-Brown (2025) found that participants who spent time in nature on the campus of Aukland University of Technology experienced lower chronic stress, higher perceived well-being, and reported positive feelings. In the present study, the context of this CURE may offer an explanation for students’ positive emotional responses, although further research is needed to understand our participants’ emotional experiences during the project.

Our findings also contribute to practical guidance for CURE design. Because there are many possibilities for the activities that can be included in a CURE, identifying data collection as a potential contributor to project ownership gives instructors more concrete guidance for promoting this outcome.

The results of the confirmatory factor analysis indicated that the data collected in this context did not support the structure of the POS. Similar findings have been reported in two other studies conducted in undergraduate biology settings. Although Corwin et al. (2018) examined inquiry-based and traditional laboratory courses in addition to CUREs, they identified substantial correlating errors in three item pairs that were also observed in the present study (C1 with C2, C6 with C7, and E14 with E15). They additionally reported correlating errors between C9 and C10 and among E14, E15, and E16. Likewise, Hester et al. (2018) assessed the dimensionality of the POS and found that the POS did not conform to the proposed two-factor structure. Their exploratory factor analysis identified four dimensions, with two of the dimensions containing items from the original content ownership subscale, and two dimensions containing a mixture of items from both original subscales. Together, these findings suggest that the POS may require revision to more accurately capture project ownership in undergraduate science contexts similar to those of its intended use.

### Limitations and Future Research

This study incorporated a quasi-controlled experimental design, with many consequential variables held constant across groups (e.g., instructor, course activities and assessments, instructional approach, student team selection, etc.). However, requiring students to collect data introduces a difference in the amount of time they spend on the research project. Consequently, time-on-task may complicate interpretation of the observed association between data collection and project ownership. At the same time, time-on-task may not simply be a competing explanation. Students often identify time and effort as contributors to project ownership (Dounas-Frazer et al., 2020; Yang & McDonnell, 2024), suggesting that increased time-on-task may be a mechanism through which data collection contributes to ownership. In the present CURE, the additional time associated with data collection was relatively small, as students typically spent one minute or less making their tree observations each week. Nevertheless, repeated participation in this activity may have reinforced students’ sense that they were contributing to the project, despite the relatively small amount of time involved.

While our findings describe the association between data collection and project ownership in this context, they do not explain how or why data collection may contribute to project ownership. Understanding these processes would help clarify the relationship between data collection and ownership. One approach is to examine students’ reflections on their data collection experiences and how those experiences shape their project ownership and the research process more broadly. These reflections could also be gathered across CUREs that incorporate different focal systems. Examining students’ reflections on their data collection experiences could help clarify whether project ownership is shaped by the act of collecting data, the additional time and effort invested in the project, the nature of the context in which they collected data, or some combination of factors.

Although the instrument has demonstrated valid inferences in previous studies, our sample did not fully support its structure. This finding suggests that in this context the relationships among items may differ from those proposed by the original measurement model, which could affect the interpretation of the subscale scores used in our subsequent analyses. Consequently, conclusions involving relationships among the underlying constructs should be interpreted with caution. Future research should continue to investigate the dimensionality and measurement properties of the instrument across populations.

## Conclusion

CUREs are multifaceted learning experiences that can foster valuable student outcomes (Hanauer et al., 2012). Given resource limitations imposed in most educational contexts, it is increasingly important to understand how specific activities contribute to those benefits so that learning experiences can be designed to maximize efficiency and impact. We examined novel data collection for its specific relationship with project ownership in a lecture-based biology CURE.

Consistent with our hypothesis, students who collected their own data reported higher project ownership than students who analyzed instructor-provided data. Our findings further suggest that the difference in ownership may have been driven by students’ positive emotional responses to the project. Our study demonstrates that examining CURE outcomes at the level of individual activities provides a productive framework for investigating the processes that underlie specific student outcomes. Together, these results provide support for data collection as an activity that may contribute to the development of project ownership and practical guidance for the design of CUREs that foster this outcome.

## Acknowledgements

This material is based upon work supported by the National Science Foundation under Grant No. 2438851, the National Science Foundation Graduate Research Fellowship Program under Grant No. 2235783, and the Plant Biology Department of Michigan State University. Any opinions, findings, and conclusions or recommendations expressed in this material are those of the author(s) and do not necessarily reflect the views of the National Science Foundation.

## References

Alcamo, J., Bennett, E. M., & Millennium Ecosystem Assessment (Program) (Eds.). (2003). Ecosystems and human well-being: A framework for assessment. Island Press.

Auchincloss, L. C., Laursen, S. L., Branchaw, J. L., Eagan, K., Graham, M., Hanauer, D. I., Lawrie, G., McLinn, C. M., Pelaez, N., Rowland, S., Towns, M., Trautmann, N. M., Varma-Nelson, P., Weston, T. J., & Dolan, E. L. (2014). Assessment of Course-Based Undergraduate Research Experiences: A Meeting Report. CBE—Life Sciences Education, 13(1), 29–40. 10.1187/cbe.14-01-0004

Baklien, B., Marthoenis, M., & Thurston, M. (2024). Existential Well-Being in Nature: A Cross-Cultural and Descriptive Phenomenological Approach. Journal of Medical Humanities, 45(3), 225–242. 10.1007/s10912-024-09846-0

Bandalos, D. L., & Finney, S. J. (2018). Factor Analysis: Exploratory and Confirmatory. In The Reviewer’s Guide to Quantitative Methods in the Social Sciences (2nd ed.). Routledge.

Bolker, B. & R Development Core Team. (2023). bbmle: Tools for General Maximum Likelihood Estimation (Version R package version 1.0.25.1) [Computer software]. https://CRAN.R-project.org/package=bbmle

Brown Urban, J., & Trochim, W. (2009). The Role of Evaluation in Research—Practice Integration Working Toward the ‘“Golden Spike.”’ American Journal of Evaluation, 30(4), 538–553. 10.1177/1098214009348327

Casper, A. M., & Laporte, M. M. (2024). A CURE Lab in Introductory Biology at a Regional Comprehensive University Negatively Impacts Student Success in the Associated Lecture Course Among Students from Groups Underrepresented in Science. CBE—Life Sciences Education, 23(2), ar25. 10.1187/cbe.23-06-0122

CATME Project. (n.d.). Retrieved October 20, 2026, from https://catme.org

Cohen, L., Manion, L., & Morrison, K. (2018). Factor analysis, cluster analysis and structural equation modeling. In Research methods in education (Eighth edition). Routledge.

Cooper, K. M., Blattman, J. N., Hendrix, T., & Brownell, S. E. (2019). The Impact of Broadly Relevant Novel Discoveries on Student Project Ownership in a Traditional Lab Course Turned CURE. CBE—Life Sciences Education, 18(4), ar57. 10.1187/cbe.19-06-0113

Cooper, K. M., Knope, M. L., Munstermann, M. J., & Brownell, S. E. (2020). Students Who Analyze Their Own Data in a Course-Based Undergraduate Research Experience (CURE) Show Gains in Scientific Identity and Emotional Ownership of Research. Journal of Microbiology & Biology Education, 21(3), 10.1128/jmbe.v21i3.2157. https://doi.org/10.1128/jmbe.v21i3.2157

Corwin, L. A., Graham, M. J., & Dolan, E. L. (2015). Modeling Course-Based Undergraduate Research Experiences: An Agenda for Future Research and Evaluation. CBE—Life Sciences Education, 14(1), es1. 10.1187/cbe.14-10-0167

Corwin, L. A., Ramsey, M. E., Vance, E. A., Woolner, E., Maiden, S., Gustafson, N., & Harsh, J. A. (2022). Students’ Emotions, Perceived Coping, and Outcomes in Response to Research-Based Challenges and Failures in Two Sequential CUREs. CBE Life Sciences Education, 21(2), ar23. 10.1187/cbe.21-05-0131

Corwin, L. A., Runyon, C. R., Ghanem, E., Sandy, M., Clark, G., Palmer, G. C., Reichler, S., Rodenbusch, S. E., & Dolan, E. L. (2018). Effects of Discovery, Iteration, and Collaboration in Laboratory Courses on Undergraduates’ Research Career Intentions Fully Mediated by Student Ownership. CBE—Life Sciences Education, 17(2), ar20. 10.1187/cbe.17-07-0141

Corwin, L. A., Runyon, C., Robinson, A., & Dolan, E. L. (2015). The Laboratory Course Assessment Survey: A Tool to Measure Three Dimensions of Research-Course Design. CBE—Life Sciences Education, 14(4), ar37. 10.1187/cbe.15-03-0073

Dounas-Frazer, D. R., Ríos, L., & Lewandowski, H. J. (2020, January 13). Preliminary model for student ownership of projects. 2019 Physics Education Research Conference Proceedings. 10.1119/perc.2019.pr.Dounas-Frazer

Erdriani, D. Darmansyah, & Hidayati, A. (2026). The overriding influence of prior academic performance: Why GPA matters more than psychological factors in predicting student achievement.Journal of Applied Research in Higher Education, 1–7. 10.1108/JARHE-09-2025-0780

Fox, J., & Weisberg, S. (2019). An {R} Companion to Applied Regression [Computer software]. Sage. https://www.john-fox.ca/Companion/

Graham, M. J., Frederick, J., Byars-Winston, A., Hunter, A.-B., & Handelsman, J. (2013). Increasing Persistence of College Students in STEM. Science, 341(6153), 1455–1456. 10.1126/science.1240487

Hanauer, D. I., & Dolan, E. L. (2014). The Project Ownership Survey: Measuring Differences in Scientific Inquiry Experiences. CBE—Life Sciences Education, 13(1), 149–158. 10.1187/cbe.13-06-0123

Hanauer, D. I., Frederick, J., Fotinakes, B., & Strobel, S. A. (2012). Linguistic Analysis of Project Ownership for Undergraduate Research Experiences. CBE—Life Sciences Education, 11(4), 378–385. 10.1187/cbe.12-04-0043

Hanauer, D. I., Graham, M. J., Arnold, R. J., Ayuk, M. A., Balish, M. F., Beyer, A. R., Butela, K. A., Byrum, C. A., Chia, C. P., Chung, H.-M., Clase, K. L., Conant, S., Coomans, R. J., D’Elia, T., Diaz, J., Diaz, A., Doty, J. A., Edgington, N. P., Edwards, D. C., … Sivanathan, V. (2022). Instructional Models for Course-Based Research Experience (CRE) Teaching. CBE— Life Sciences Education, 21(1), ar8. 10.1187/cbe.21-03-0057

Hanauer, D. I., Graham, M. J., & Hatfull, G. F. (2016). A Measure of College Student Persistence in the Sciences (PITS). CBE—Life Sciences Education, 15(4), ar54. 10.1187/cbe.15-09-0185

Hester, S. D., Nadler, M., Katcher, J., Elfring, L. K., Dykstra, E., Rezende, L. F., & Bolger, M. S. (2018). Authentic Inquiry through Modeling in Biology (AIM-Bio): An Introductory Laboratory Curriculum That Increases Undergraduates’ Scientific Agency and Skills. CBE— Life Sciences Education, 17(4), ar63. 10.1187/cbe.18-06-0090

Hewitt, H. B., Simon, M. N., Mead, C., Grayson, S., Beall, G. L., Zellem, R. T., Tock, K., & Pearson, K. A. (2023). Development and assessment of a course-based undergraduate research experience for online astronomy majors. Physical Review Physics Education Research, 19(2), 020156. 10.1103/PhysRevPhysEducRes.19.020156

Indorf, J. L., Weremijewicz, J., Janos, D. P., & Gaines, M. S. (2019). Adding Authenticity to Inquiry in a First-Year, Research-Based, Biology Laboratory Course. CBE—Life Sciences Education, 18(3), ar38. 10.1187/cbe.18-07-0126

James, G., Witten, D., Hastie, T., Tibshirani, R., & Taylor, J. (2023). Linear Regression. In G. James, D. Witten, T. Hastie, R. Tibshirani, & J. Taylor (Eds.), An Introduction to Statistical Learning: With Applications in Python (pp. 69–134). Springer International Publishing. 10.1007/978-3-031-38747-0_3

Jordan, T. C., Burnett, S. H., Carson, S., Caruso, S. M., Clase, K., DeJong, R. J., Dennehy, J. J., Denver, D. R., Dunbar, D., Elgin, S. C. R., Findley, A. M., Gissendanner, C. R., Golebiewska, U. P., Guild, N., Hartzog, G. A., Grillo, W. H., Hollowell, G. P., Hughes, L. E., Johnson, A., … Hatfull, G. F. (2014). A Broadly Implementable Research Course in Phage Discovery and Genomics for First-Year Undergraduate Students. mBio, 5(1), 10.1128/mbio.01051-13. https://doi.org/10.1128/mbio.01051-13

Kloser, M. J., Brownell, S. E., Shavelson, R. J., & Fukami, T. (2013). Effects of a Research-Based Ecology Lab Course: A Study of Nonvolunteer Achievement, Self-Confidence, and Perception of Lab Course Purpose. Journal of College Science Teaching, 42(3), 72–81. (edsjsr.43631798).

Knekta, E., Runyon, C., & Eddy, S. (2019). One Size Doesn’t Fit All: Using Factor Analysis to Gather Validity Evidence When Using Surveys in Your Research. CBE Life Sciences Education, 18(1), rm1. 10.1187/cbe.18-04-0064

Kuh, G., Kinzie, J., Cruce, T., Shoup, R., & Gonyea, R. (2007). Connecting the Dots: Multi-Faceted Analyses of the Relationships between Student Engagement Results from the NSSE, and the Institutional Practices and Conditions That Foster Student Success [Revised Final Report prepared for Lumina Foundation for Education]. Indiana University Bloomington.

Linn, M. C., Palmer, E., Baranger, A., Gerard, E., & Stone, E. (2015). Undergraduate research experiences: Impacts and opportunities. Science, 347(6222), 1261757. 10.1126/science.1261757

Mardia, K. V. (1974). Applications of Some Measures of Multivariate Skewness and Kurtosis in Testing Normality and Robustness Studies. Sankhyā: The Indian Journal of Statistics, Series B (1960-2002), 36(2), 115–128. (edsjsr.25051892).

Milner-Bolotin, M. (2001). The effects of topic choice in project -based instruction on undergraduate physical science students’ interest, ownership, and motivation [Ph.D., The University of Texas at Austin]. https://www.proquest.com/docview/304720967/abstract/B4C4CDA517214B77PQ/1

Olivos, P., & Clayton, S. (2017). Self, Nature and Well-Being: Sense of Connectedness and Environmental Identity for Quality of Life. In G. Fleury-Bahi, O. Navarro, & E. Pol (Eds.), Handbook of Environmental Psychology and Quality of Life Research (1st ed. 2017). Springer International Publishing : Imprint: Springer. 10.1007/978-3-319-31416-7

R Core Team. (2024). R: A Language and Environment for Statistical Computing [Computer software]. R Foundation for Statistical Computing. https://www.R-project.org/

Revelle, W. (2026). psych: Procedures for Psychological, Psychometric, and Personality Research (Version R package version 2.6.9) [Computer software]. Northwestern University. https://CRAN.R-project.org/package=psych

Rodenbusch, S. E., Hernandez, P. R., Simmons, S. L., & Dolan, E. L. (2016). Early Engagement in Course-Based Research Increases Graduation Rates and Completion of Science, Engineering, and Mathematics Degrees. CBE—Life Sciences Education, 15(2), ar20. 10.1187/cbe.16-03-0117

Rosseel, Y. (2012). lavaan: An R package for structural equation modeling [Computer software].

Rowland, S. L., Lawrie, G. A., Behrendorff, J. B. Y. H., & Gillam, E. M. J. (2012). Is the undergraduate research experience (URE) always best?: The power of choice in a bifurcated practical stream for a large introductory biochemistry class. Biochemistry and Molecular Biology Education, 40(1), 46–62. 10.1002/bmb.20576

Satusky, M. J., Wilkins, H., Hutson, B., Nasiri, M., King, D. E., Erie, D. A., & Freeman, T. C. Jr. (2022). CUREing Biochemistry Lab Monotony. Journal of Chemical Education, 99(12), 3888–3898. 10.1021/acs.jchemed.2c00357

Shaffer, C. D., Alvarez, C., Bailey, C., Barnard, D., Bhalla, S., Chandrasekaran, C., Chandrasekaran, V., Chung, H.-M., Dorer, D. R., Du, C., Eckdahl, T. T., Poet, J. L., Frohlich, D., Goodman, A. L., Gosser, Y., Hauser, C., Hoopes, L. L. M., Johnson, D., Jones, C. J., … Wakimoto, B. (2010). The Genomics Education Partnership: Successful Integration of Research into Laboratory Classes at a Diverse Group of Undergraduate Institutions. CBE—Life Sciences Education, 9(1), 55–69. 10.1187/09-11-0087

Souter-Brown, G. (2025). Urban Greenery for Health. In Designing Therapeutic Environments. Routledge.

Tabachnick, B. G., & Fidell, L. S. (2013). Using Multivariate Statistics (6th ed.). Pearson.

Theobald, E. (2018). Students Are Rarely Independent: When, Why, and How to Use Random Effects in Discipline-Based Education Research. CBE-LSE. 10.1187/cbe.17-12-0280

Urban, J. B., Hargraves, M., & Trochim, W. M. (2014). Evolutionary Evaluation: Implications for evaluators, researchers, practitioners, funders and the evidence-based program mandate. Evaluation and Program Planning, 45, 127–139. 10.1016/j.evalprogplan.2014.03.011

Wiley, J. (2009). Student ownership of learning: An analysis [M.Ed., University of Hawai’i at Manoa]. https://www.proquest.com/docview/304894535/abstract/9707F44D730947EAPQ/1

Yang, A., & McDonnell, L. (2024). Student definitions of ownership and perceived ways ownership influences writing in a biology laboratory class. Journal of Microbiology & Biology Education, 25(1), e00197–23. 10.1128/jmbe.00197-23

