## Supplemental Materials for "How Does Data Collection Influence Student Project Ownership in a Course-Based Undergraduate Research Experience?"

**Table S1** *Examining model misfit using correlation residuals and modification indices*

| Item Pair | MI | r |
| --- | --- | --- |
| C1-C2 | 46.76 | .37 |
| C6-C7 | 47.32 | .29 |
| E4-E6 | 51.1 | .24 |
| E2-E6 | 24.64 | -.1 |
| E4-E5 | 34.79 | .23 |
| E5-E6 | 42.81 | .29 |
| C2-C6 | 5.21 | -.12 |
| C9-C2 | 4.45 | -.13 |
| C3-C5 | 5.671 | .11 |
| C3-C7 | 6.72 | .13 |
| C3-C9 | 14 | .25 |
| C3-E2 | 3.45 | -.12 |
| C4-C6 | 5.35 | -.13 |
| E4-C4 | 6.4 | .16 |
| C7-E1 | 6.36 | -.13 |
| C9-E5 | 2.96 | .11 |
